# Ethyl cellulose ethanol as a biomaterial platform for neoadjuvant immunomodulation

**DOI:** 10.64898/2026.12.21.774641

**Authors:** Miguel Salgado, Sarah Mekha, Erika Chelales, Katriana von Windheim, Rebecca Bacon, Smita Nair, Brian Crouch, Nirmala Ramanujam

**Author notes:** co-first authors (Miguel Salgado, Sarah Mekha). co-senior authors (Smita Nair, Brian Crouch, Nirmala Ramanujam).

## Abstract

Immunotherapy has improved outcomes in triple-negative breast cancer (TNBC), yet many tumors remain refractory due to immunosuppressive mechanisms that limit effective T cell responses. Building on previous evidence that ethyl cellulose–ethanol (ECE) ablation can modulate the tumor immune environment, we investigated whether this injectable, polymer-assisted platform could complement systemic therapies to alter residual-tumor immune composition and improve metastatic disease outcomes. In the aggressive, immunotherapy-resistant 4T1 TNBC model, we first evaluated ECE combined with systemic cyclophosphamide, with or without PD-1 blockade, and subsequently examined selected regimens in a neoadjuvant surgical resection study. Both ECE-containing regimens were associated with favorable outcomes, without a consistent additional benefit from PD-1 blockade. ECE combined with Sys CP alone also increased T cell infiltration and improved outcomes, suggesting that immune activation can be achieved, in part, independent of checkpoint blockade. The incorporation of surgical resection enabled evaluation of residual-tumor immune composition and subsequent metastatic outcomes in a perioperative setting. These outcomes were accompanied by increased proportions of CD4^+^ and CD8^+^ T cells among viable cells recovered from residual tumors, supported by histological evidence of lymphocyte infiltration. Taken together, these findings demonstrate that systemic treatment regimens coupled with ECE ablation are associated with a T-cell-enriched residual tumor microenvironment and improved disease outcomes, supporting further investigation of ECE as a complementary neoadjuvant intervention.

**Funding Statement:** This work was funded in part by DoD award HT9425-24-1-1055.

## Introduction

Surgical resection can provide durable control of localized solid tumors, yet metastatic recurrence remains a threat when occult disease persists beyond the operative field. The interval before surgery is therefore biologically important because the intact tumor remains both a source of antigen and a site of active immune regulation. Preclinical and clinical investigations suggest that interventions administered before surgery, including immunotherapy and local ablation, can alter intratumoral immune responses and potentially influence subsequent disease outcomes.^1, 2^ Together, these findings highlight the neoadjuvant period as an opportunity to modulate antitumor immunity while the primary tumor remains intact.

Local tumor ablation can modulate antitumor immunity by destroying tissue *in situ*, releasing tumor antigens and inflammatory signals before resection.^3^ Clinical studies of microwave ablation in breast cancer have demonstrated systemic immune responses, including T-cell activation. Preclinical studies have further demonstrated antitumor immune responses within treated tumors and at distant sites, both with and without checkpoint blockade. However, the ability of local ablation to generate systemic immune responses capable of controlling metastatic disease may be limited by immunosuppressive myeloid populations. Myeloid-derived suppressor cells (MDSCs) can promote the establishment of metastatic niches and contribute to resistance to immunotherapy. Indeed, preclinical studies have shown that certain ablation approaches can increase suppressive myeloid inflammation, potentially undermining systemic antitumor immunity.^4^

Ethyl cellulose-ethanol (ECE) ablation is a well-established means to control the distribution of injected ethanol within tissues.^5,6^ Adding ethyl cellulose increases injectate viscosity and forms an intratumoral gel in aqueous tissue, retaining ethanol near the injection site and increasing ablative coverage over ethanol alone.^5–7^ These properties have enabled controlled localization of the ablative agent within tissues informing subsequent investigations of localized ablation in naturally occurring feline head-and-neck cancers and a swine cervix model ^8,9^ Beyond enabling localized tissue destruction, ECE has also demonstrated immunomodulatory effects in preclinical tumor models. In previous studies, we have demonstrated favorable antitumor responses to ECE-based treatment in poorly invasive and nonmetastatic mammary tumor models, including increased T-cell infiltration, improved tumor control, and prolonged survival.

As discussed above, achieving durable disease control remains a significant challenge in aggressive, highly metastatic tumors, particularly when immunosuppressive mechanisms limit effective T-cell responses. The orthotopic 4T1 model, characterized by rapid tumor growth, an immunosuppressive microenvironment, and spontaneous metastasis to the lungs and other organs in immunocompetent mice, provides a relevant setting for investigating this challenge.^21,22^ We previously evaluated ECE in this model to determine whether local ablation could modulate the immunosuppressive tumor microenvironment and reduce metastatic disease.^10^ ECE alone did not significantly increase tumor-infiltrating CD8^+^ T cells or improve survival; however it did significantly reduced granulocytic MDSCs and lung metastatic burden, demonstrating its ability to modulate aspects of the immunosuppressive tumor microenvironment.^10^ These findings provide a rationale for investigating whether combining ECE with systemic therapies can promote T-cell infiltration and improve metastatic disease control in tumors with established immunosuppressive characteristics.

The increasing use of chemotherapy and immune checkpoint blockade in neoadjuvant treatment regimens provides a clinically relevant opportunity to investigate ECE as a complementary local intervention before surgery. In the KEYNOTE-522 trial, neoadjuvant pembrolizumab plus chemotherapy followed by adjuvant pembrolizumab increased estimated 60-month overall survival from 81.7% to 86.6%.^11^ Distant recurrence remained the most common first event in an exploratory analysis, highlighting the continued importance of metastatic disease control. ^12^ This clinical context motivates investigating whether ECE can complement systemic therapies by altering the immune composition of residual tumor, alongside evaluation of subsequent metastatic outcomes. Building on our previous findings in the 4T1 model, we investigated whether ECE ablation combined with systemic cyclophosphamide, with or without PD-1 blockade, could alter residual-tumor immune composition before resection and delay subsequent detectable metastatic progression. Cyclophosphamide was selected for its antineoplastic and immunomodulatory effects, including reported effects on regulatory T-cell function, while PD-1 blockade was included to test whether checkpoint inhibition could provide additional benefit. ^13^

We first systematically evaluated individual and combined treatments in orthotopic 4T1-Luc tumors, then advanced the two ECE-cyclophosphamide regimens into a separate neoadjuvant resection study to characterize residual-tumor immune composition, subsequent metastatic progression, and survival. At resection, both ECE-containing regimens significantly increased the proportions of leukocytes (CD45^+^), including total T cells (CD3^+^), helper T cells (CD4^+^), and cytotoxic T cells (CD8^+^), among viable tumor-derived cells. These changes were accompanied by reduced primary tumor burden, delayed metastatic detection, and improved survival relative to controls. Together, these findings demonstrate that ECE-containing regimens are associated with a T-cell-enriched residual tumor microenvironment and improved disease outcomes in an aggressive, spontaneously metastatic model, supporting further investigation of ECE as a complementary neoadjuvant intervention. As an injectable, polymer-assisted ablation platform that does not require external energy delivery, ECE may offer a relatively simple approach for integration with systemic therapies during the neoadjuvant period.

## Results

### Evaluation of ECE-Based Combination Therapies in an Aggressive Metastatic Tumor Model

We performed two studies in mice as shown in **Figure 1**. In the first study, we systematically compared ECE, systemic cyclophosphamide (Sys CP), and PD-1 blockade, individually and in combination. Treatments began when tumors became palpable (~50 mm^3^ in volume, defined as Day X) with Sys CP, ECE (Day X+1), and/or αPD-1 on Days X+3, X+6, and X+8. Mice not randomized to a group containing ECE received a sham saline injection. All combinations were assessed in the first study (**Figure 1A**). A subset (saline, ECE + Sys CP, and ECE + Sys CP + αPD-1) were assessed in a follow-up study where surgery was added 33-34 days after tumor inoculation (**Figure 1B**). Based on the outcomes of this initial study, ECE + Sys CP and ECE + Sys CP + αPD-1 were advanced into a second study incorporating surgical resection 33–34 days after tumor inoculation to evaluate residual-tumor immune composition, metastatic progression, and survival.

**Figure 1.**
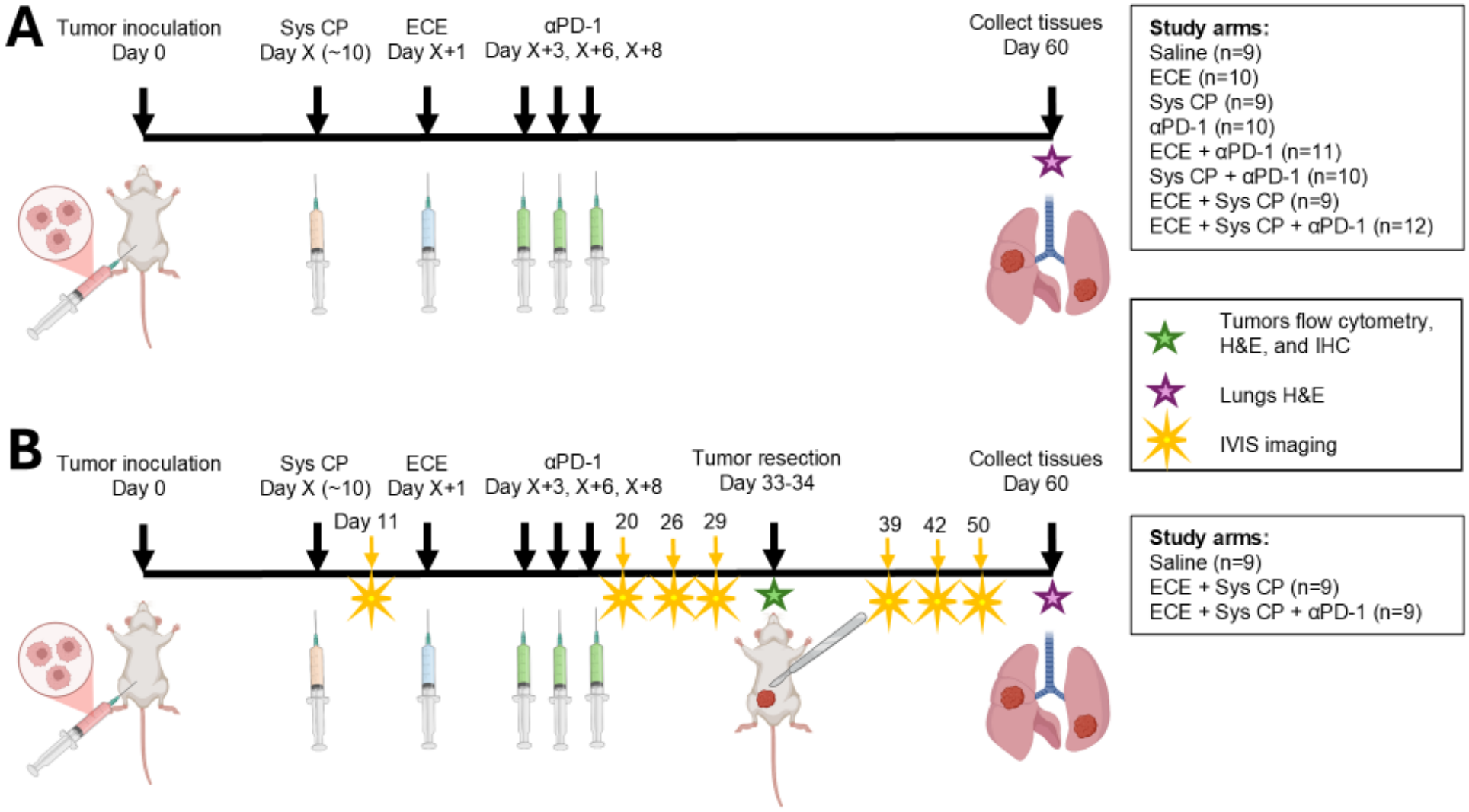
Therapy schematics for combination therapy experiment and follow-up neoadjuvant experiment. (A) Study timeline for treatment of orthotopic 4T1-luc tumors with Sys CP, ECE or sham injection, and αPD-1. (B) Same study timeline with tumor resection surgery. Green star indicates endpoints for tumors removed at surgery. Purple star indicates endpoint for lungs removed at survival. Sun indicates IVIS imaging. Number of mice per group is indicated in the figure legends.

We evaluated the effects of individual and combined treatments on primary tumor growth, metastatic burden, and overall survival. Mice bearing triple negative 4T1 tumors were randomized to one of eight groups: triple therapy with ECE + Sys CP + αPD-1, combination of two of the three agents, monotherapy with each agent, or sham saline ablation as a control. We used the 4T1 tumor model, which is an aggressive and highly metastatic murine TNBC model that secretes high levels of granulocyte colony stimulating factor (G-CSF) ^14–17^. This model was selected based on its aggressive metastatic behavior and established immunosuppressive characteristics.

The systematic comparison of individual and combined treatments identified ECE-containing regimens with favorable tumor control and survival outcomes **(Figure 2). Figure 2A** shows that the combination of all three treatments (ECE + Sys CP + αPD-1) significantly reduced tumor volume relative to αPD-1-treated mice alone. Mice treated with Sys CP, Sys CP + αPD-1, ECE + Sys CP, and ECE + Sys CP + αPD-1 had significantly better survival outcomes than αPD-1 alone (**Figure 2B**), with mice treated with **the two ECE–Sys CP regimens** surviving the longest. **Figure 2C** shows representative H&E images from necropsied lungs. Though lung metastases were observed in all treated groups, representative histology suggested fewer metastatic lesions in the ECE + Sys CP + αPD-1 group. Additionally, three mice treated with ECE + Sys CP + αPD-1 reached day 60 with no palpable primary tumor (**Supplemental Figure S1A**). We investigated the lungs of these three mice and found minimal evidence of metastatic disease (**Supplemental Figure S1B**). We found that the addition of other ICB antibodies, αPD-L1 or αCTLA-4, provided no distinguishable tumor control or survival benefit (**Supplemental Figure S2**).

**Figure 2.**
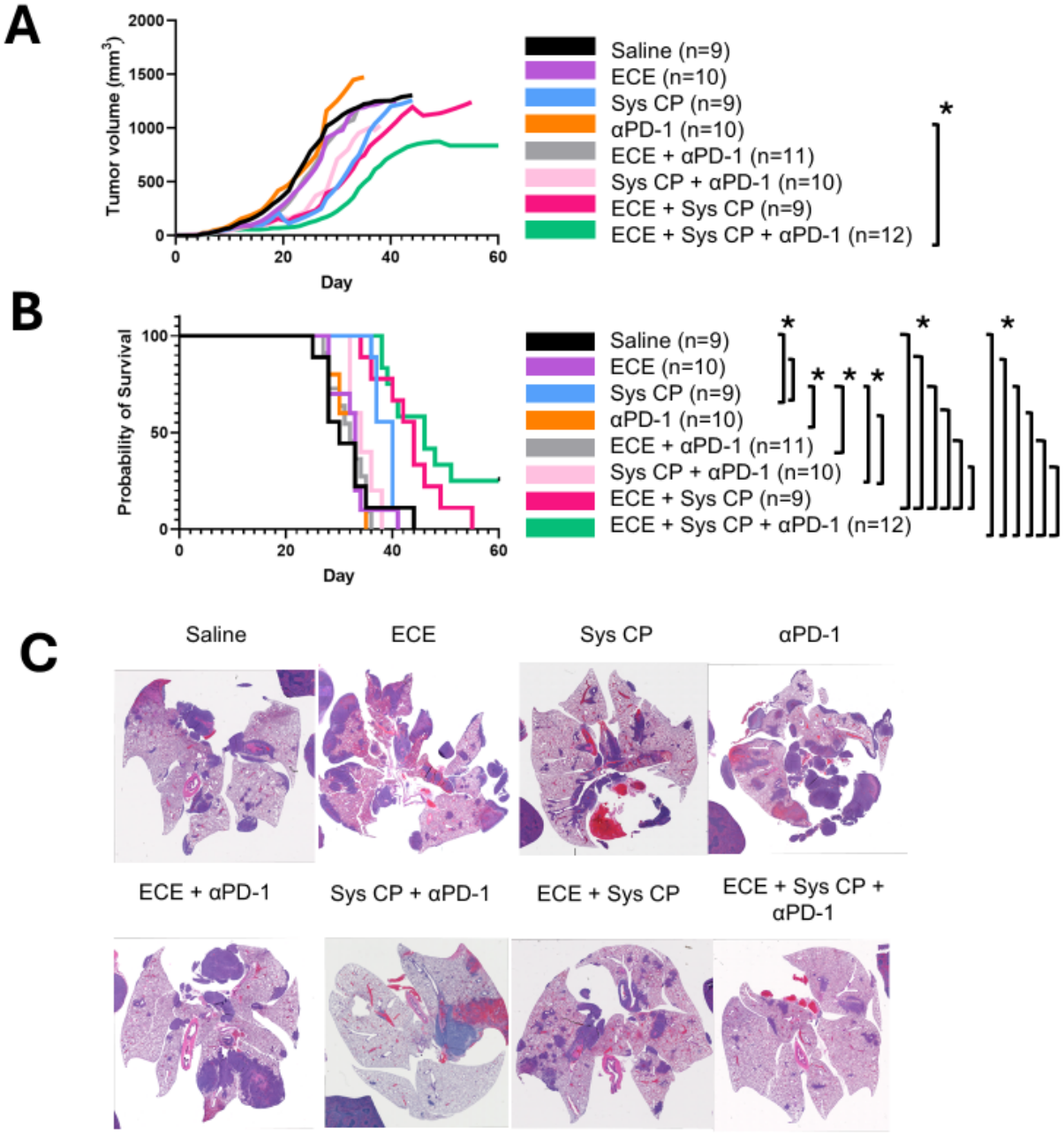
Systematic comparison of ECE ablation, systemic cyclophosphamide, and PD-1 blockade on tumor growth and survival. (A) Average tumor growth curves determined by caliper measurements for monotherapies, double therapies, and triple therapy. Statistical differences of Day 60 post-inoculation determined by ANOVA and post-hoc Tukey’s HSD; significance (p<0.05). (B) Survival curves for each treatment group. Statistical differences determined by log-rank (Mantel-Cox) test; significance (p<0.05). (C) Representative lung H&E with metastasis for each treatment group at the time of death or humane endpoint. Number of mice per group is indicated in the figure legend.

#### Neoadjuvant therapy with ECE and Sys CP with or without αPD-1 controls tumor growth

Based on the favorable outcomes observed with ECE + Sys CP, with or without αPD-1, we advanced both regimens into a separate study incorporating surgical resection to characterize immune composition of residual tumor before surgery, as well as the impact of neoadjuvant treatment on tumor growth, time to metastatic detection (surrogate for distant recurrence), and overall survival. Surgery was performed approximately two weeks after ECE (treated groups) or sham saline injection (control group) **to evaluate the treated tumors after an interval during which local tissue and immune responses could develop**. IVIS imaging was used to monitor the development of metastatic disease throughout the course of treatment. **Figure 3A** shows representative IVIS images for each treatment group on the day after ablation or sham saline injection (Day 11), as well as Days 20, 26, and 29. Day 29 was the final timepoint before surgery. Quantifying tumor volume with both calipers and bioluminescence flux, shown in **Figure 3B**, reveals that tumor burden was lower in both treatment groups compared to control. Tumor growth curves for each individual mouse are shown in **Supplementary Figure S3. Figure 3C** shows the primary tumor burden measured the day before surgery, demonstrating a significant reduction in primary tumor size for mice receiving ECE + Sys CP with or without αPD-1 compared to controls.

**Figure 3.**
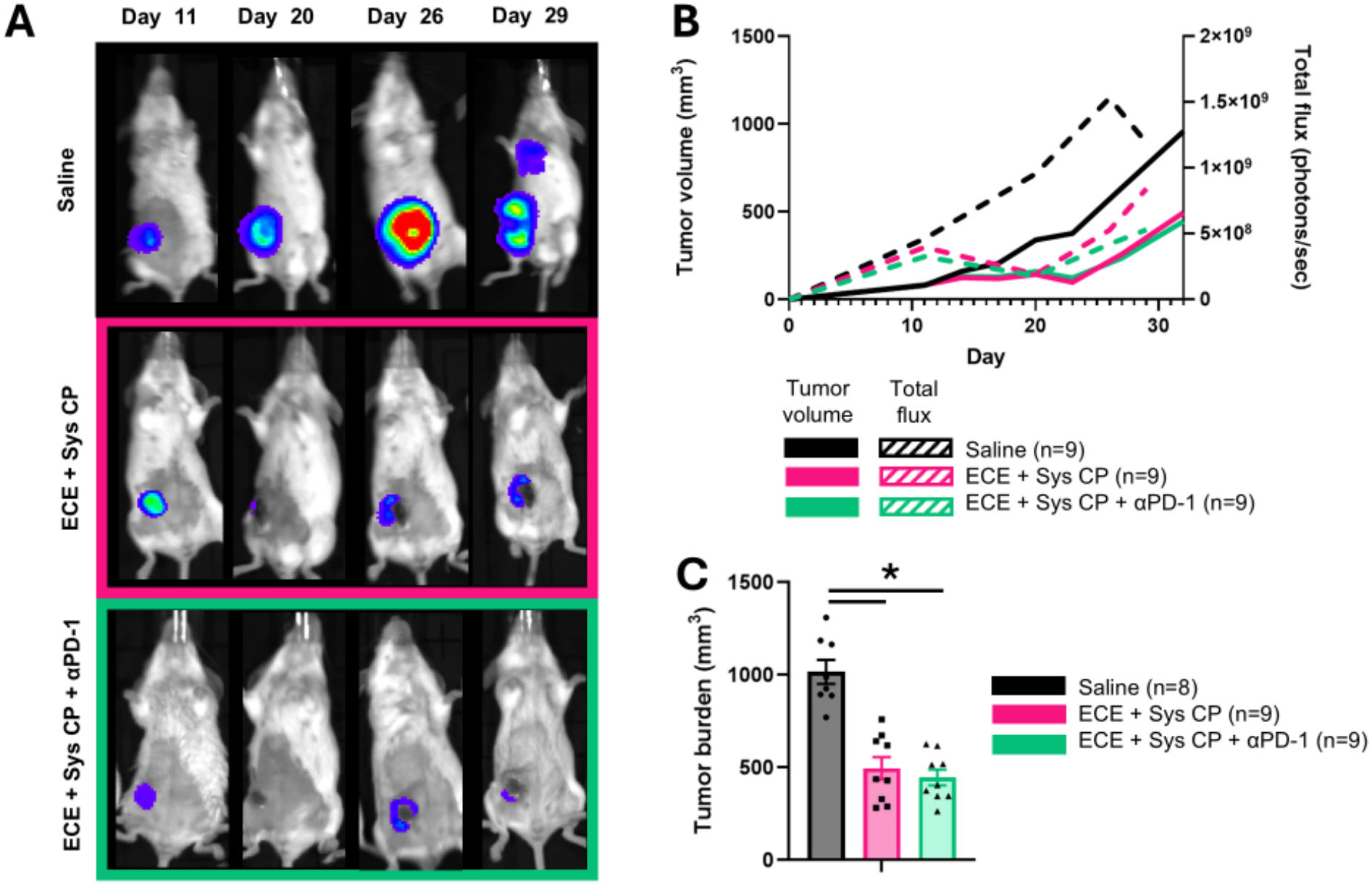
Neoadjuvant therapies ECE + Sys CP and ECE + Sys CP + αPD-1 reduce tumor growth before surgery. (A) Representative IVIS images for control and neoadjuvant therapies at timepoints indicated in figure leading up to surgery. Day 11 images show flux of primary tumor after treatment with Sys CP. Day 20, 26, and 29 images track primary tumor growth and detectable metastatic disease following completed ICB treatment. (B) Average tumor growth curves for all treatment groups leading up to surgery, determined by caliper measurements of primary tumor (solid) and IVIS total flux of primary tumor (dashed). (C) Tumor burden at timepoint before surgery (Day 32). Data show individual mice, mean, and standard error of the mean (SEM) for each group. Statistical differences determined by ANOVA and post-hoc Tukey’s HSD test; significance (p<0.05). Number of mice per group is indicated in the figure legends.

#### Neoadjuvant ECE + Sys CP with or without αPD-1 delays metastases and improves survival

As shown in **Figure 3A**, on Day 29 there was evidence of metastatic burden within the thoracic cavity in the saline control mice (top panel), whereas there was no visible signal in either treatment group (middle and bottom panel). To assess metastatic progression, we quantified total flux within the thoracic cavity (red boxes in **Supplemental Figure S4–S5**) before and after surgery. Only the control saline group exhibited visible metastases before surgery, as seen in **Figure 4A** and **Supplemental Figure S4**. After surgery (Day 39), metastases were observed in both treatment groups, ECE + Sys CP and ECE + Sys CP + αPD-1 (**Figure 4B** and **Supplemental Figure S5**). Due to heavy metastatic burden or reaching humane endpoint, control mice died or were euthanized before Day 39 despite surgery; therefore, there are no comparative images of metastatic growth for Day 39 and onward. Four of nine mice treated with ECE + Sys CP and three of nine mice treated with ECE + Sys CP + αPD-1 had observable luminescence in the thoracic cavity.

**Figure 4.**
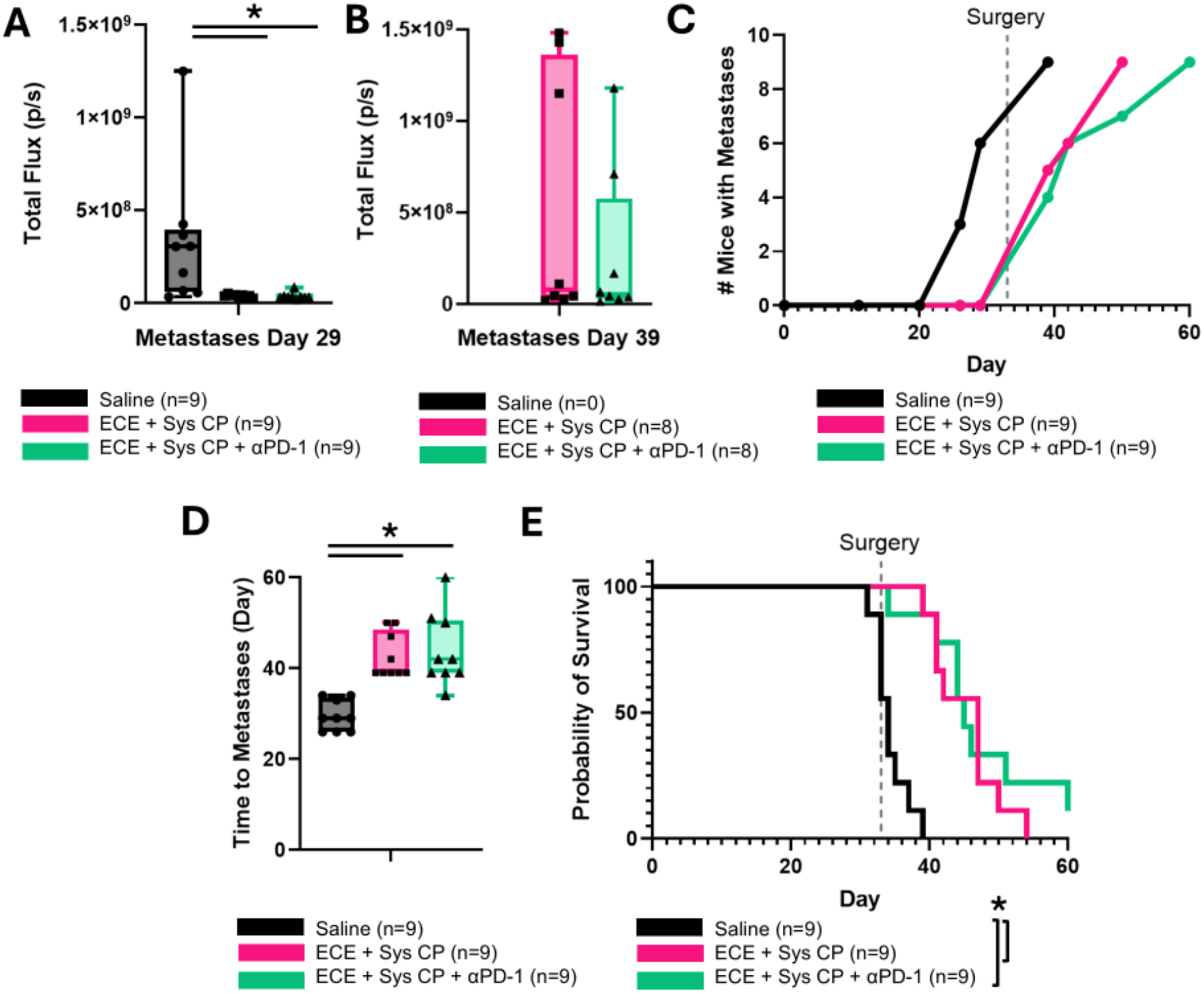
Neoadjuvant ECE-containing regimens delay metastatic detection and improve survival. (A-B) Box-and-whisker plot of total flux of thoracic cavity via IVIS at timepoints (A) before surgery (Day 29) and (B) after surgery (Day 39) of saline control mice (all saline control mice died or were euthanized due to humane endpoint before Day 39) and mice treated with neoadjuvant therapies. Points show individual mouse data for each group. (C) Line plot of cumulative number of mice on imaging days and end-of-study (Day 60), measured either by IVIS signal in thoracic cavity above background threshold (total flux > 0.1×10^9^) or visualized in excised lungs at mouse’s survival endpoint. (D) Box-and-whisker plot of time to metastatic detection, defined as the day the IVIS signal surpassed the threshold or metastases were identified in excised lungs at the survival endpoint. Points show individual mouse data for each group. (E) Survival curves for control and treated groups. Vertical line indicates timepoint of surgery. Statistical differences determined by Kruskal-Wallis and multiple comparisons by Wilcoxon test; significance (p<0.05). Statistical differences of survival curve determined by log-rank (Mantel-Cox) test; significance (p<0.05). Number of mice per group is indicated in the figure legends.

The cumulative number of mice with detectable metastases at each imaging timepoint and at end-of-study (Day 60) is shown in **Figure 4C**, based on thoracic bioluminescence exceeding the detection threshold (0.1 × 10^9^) or metastases identified in excised lungs at the survival endpoint. While the overall trends were similar between groups, neoadjuvant therapies delayed the detection of metastases, with a further delay observed in the triple therapy group after Day 42. Time to metastasis (**Figure 4D**) was extended in both ECE + Sys CP and ECE + Sys CP + αPD-1 groups compared to control, with the longest delay observed in the triple therapy group. Finally, survival was significantly improved in both neoadjuvant treatment groups relative to saline control (**Figure 4E**), with two mice in the ECE + Sys CP + αPD-1 group surviving to Day 60.

#### Neoadjuvant ECE-containing regimens increase T-cell representation in residual tumors

We have previously demonstrated that ECE reduces granulocytic gMDSCs in the 4T1 model, although ECE alone did not significantly increase CD8^+^ T-cell infiltration or improve survival. and prolongs survival ^18^. We therefore investigated the immune composition of viable residual tumor following neoadjuvant ECE + Sys CP, with or without αPD-1, focusing on T-cell populations at surgical resection. We harvested and digested the tumors, generated a single-cell suspension, and performed flow cytometry to analyze immune changes in the tumor. We used CD45 to identify all immune cells, along with CD3, CD4, and CD8 to investigate T-cell subsets. **Figure 5A** shows that the control saline group had a higher proportion of CD45 negative (CD45) cells representing the nonimmune cell compartment among viable recovered cells as a percentage of live cells compared to treatment groups. As seen in **Figure 5B**, the neoadjuvant treatment groups with and without αPD-1 demonstrated significantly increased proportions of CD45^+^ leukocytes among viable recovered cells. The CD45^+^ fraction was numerically higher with the addition of αPD-1. Similarly, both treatment groups exhibited significantly higher proportions of T cells, shown by the %CD3^+^, %CD4^+^, and %CD8^+^ within live cells. The representative flow cytometry and gating strategy, shown in **Figure 5C**, illustrates these trends. CD45^+^ cells were separated into CD3^+^ T cells and CD11b^+^ myeloid cells (**Figure 5C, middle**). CD3^+^ T cells were then separated into CD4^+^ and CD8^+^ T cells (**Figure 5C, right**).

**Figure 5.**
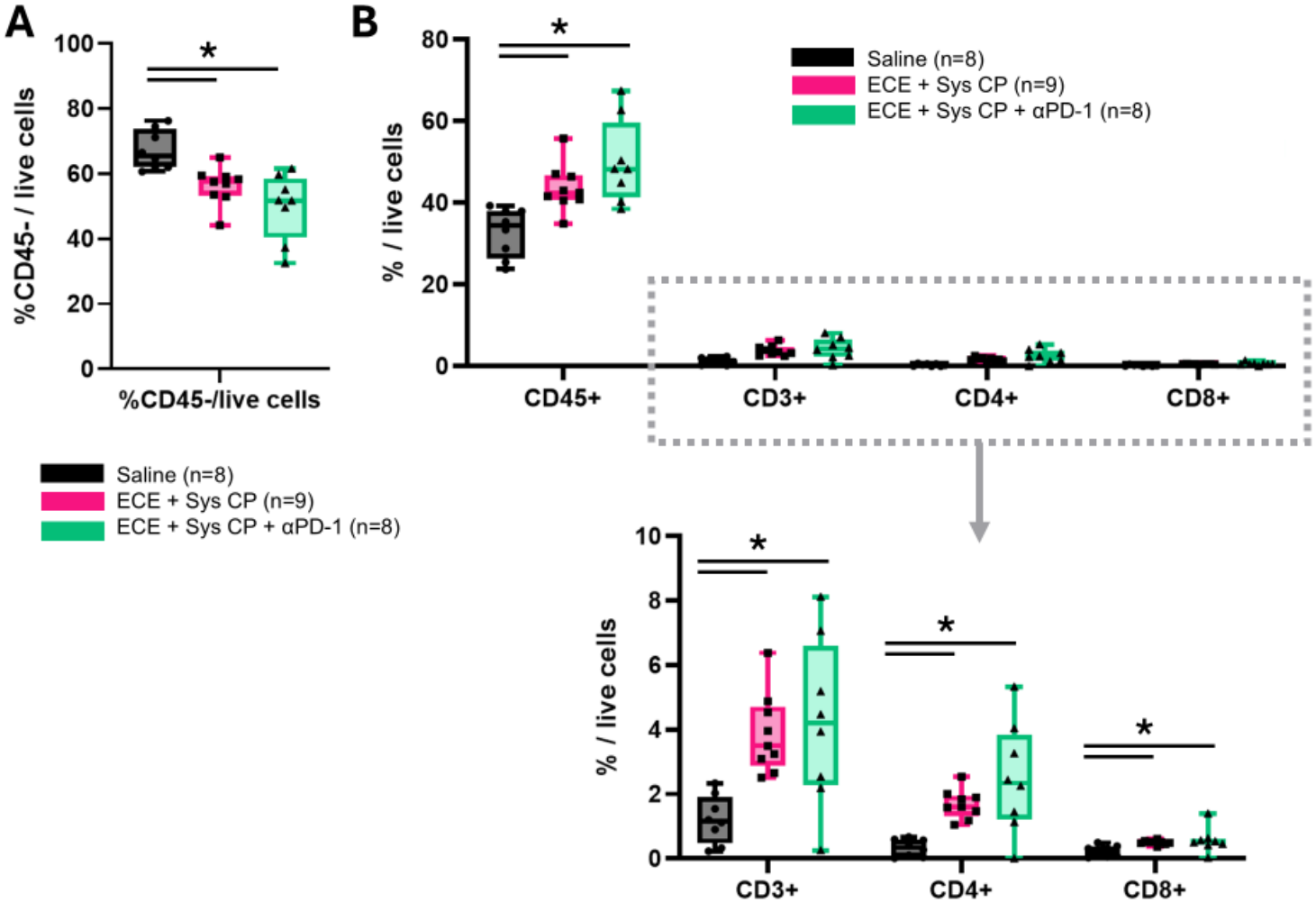
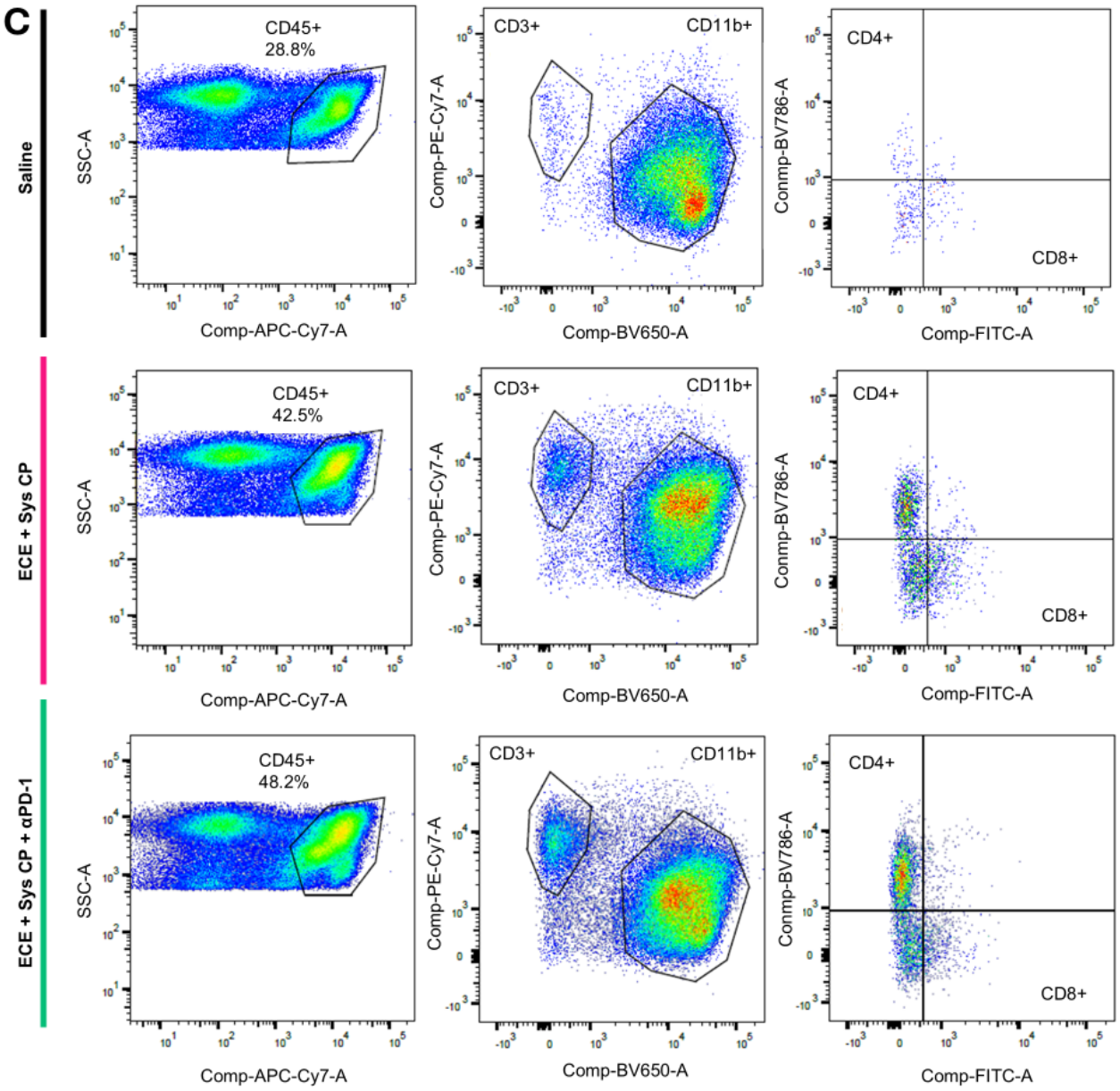
Neoadjuvant ECE-containing regimens increase T-cell fractions among viable cells recovered from residual tumors. (A) Box-and-whisker plot showing flow cytometry analysis of %CD45^-^ cells for control and neoadjuvant treatments. Points show individual mouse data for each group. (B) Box-and-whisker plot showing flow cytometry analysis of %CD45^+^, %CD3^+^, %CD4^+^, and %CD8^+^ cells. Gray dashed box is shown separately to visualize differences in T cell subsets. Points show individual mouse data for each group. (C) Representative flow gating strategy is shown. We first gate on live cells followed by CD45^+^ cells within live cells (left panel), CD3^+^ T cells and CD11b^+^ myeloid cells within CD45^+^ cells (middle panel), and CD4^+^ T cells and CD8^+^ T cells within CD3^+^ T cells (right panel). Statistical differences determined by Kruskal-Wallis’s test and pairwise Wilcoxon test; significance (p<0.05). Number of mice per group is indicated in the figure legends.

Next we performed H&E staining and immunohistochemistry (IHC) to complement the flow cytometry findings and evaluate lymphocyte infiltration within viable residual tumor tissue. **Figure 6A** shows representative 10x and 40x H&E images, as well as 40x CD4^+^CD8^+^ duplex IHC images from each group. The yellow arrowheads in the H&E 40x images indicate representative lymphocytes and the black arrowheads in the duplex IHC images indicate representative CD8 cells. A veterinary pathologist scored each mouse tumor from 0 to 4 based on the extent of tumor-infiltrating lymphocytes (TILs) within non-necrotic tumor regions, with a higher score corresponding to greater infiltration. The TIL score (**Figure 6B**), was significantly higher in both ECE + Sys CP and ECE + Sys CP + αPD-1 groups compared with saline controls, consistent with the increased T-cell proportions observed by flow cytometry.

**Figure 6.**
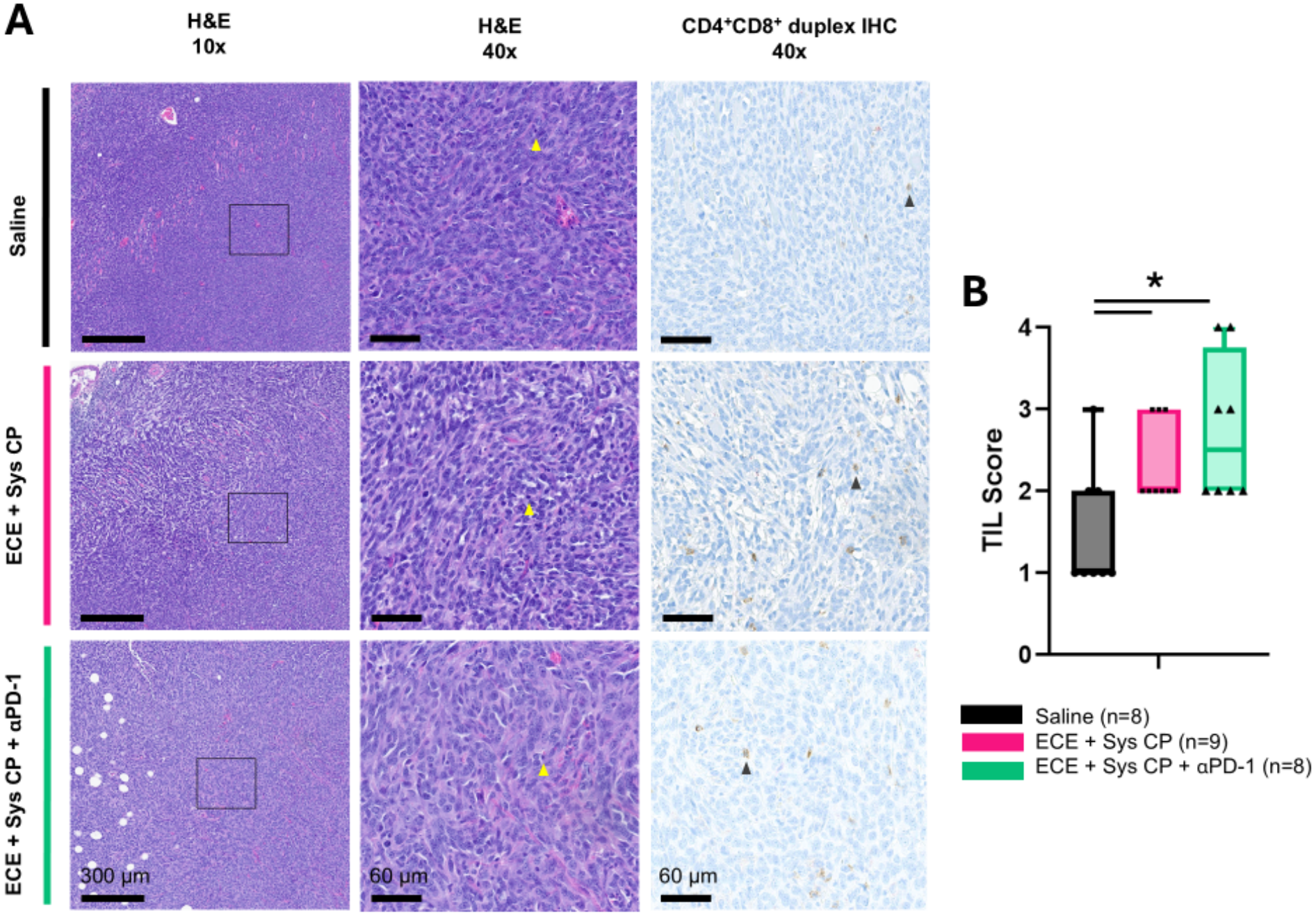
Histopathology and IHC analysis to measure tumor-infiltrating lymphocytes in mice tumors treated with neoadjuvant therapies ECE + Sys CP and ECE + Sys CP + αPD-1. (A) Histopathology of tumor sections of control and neoadjuvant treatment groups, showing H&E (left) at 10x magnification. To identify TILs, entire tumor sections were scanned at 40x magnification on both H&E and CD4^+^CD8^+^ duplex IHC. The boxes indicate representative fields selected for assessment at 40x magnification (middle), and corresponding field of view with CD4^+^CD8^+^ duplex IHC at 40x magnification (right). Yellow and black arrowheads indicate representative TIL. Scale bars indicated in the figure. (B) Box-and-whisker plot showing TIL score based on the range 0-4, performed on the H&E and CD4^+^CD8^+^ duplex IHC in conjunction. TIL score assessed as a visual average of the entire section. Points show individual mouse data for each group. Statistical differences determined by Kruskal-Wallis’s test and pairwise Wilcoxon test; significance (p<0.05). Number of mouse tumor slides (H&E paired with CD4^+^CD8^+^ duplex IHC) analyzed per group is indicated in the figure legend.

## Discussion

This study investigated the integration of ethyl cellulose–ethanol (ECE) ablation with systemic immunomodulatory therapies in a neoadjuvant surgical setting using an aggressive, spontaneously metastatic breast cancer model. ECE combined with systemic cyclophosphamide, with or without PD-1 blockade, reduced primary tumor burden, delayed metastatic detection, and improved survival relative to controls. Importantly, these outcomes were accompanied by increased T-cell representation within viable residual tumor at surgical resection, supported by histological evidence of lymphocyte infiltration. Together, these findings extend previous studies of ECE by characterizing the immune composition of tissue remaining after treatment alongside subsequent metastatic progression and survival, providing a foundation for further evaluation of this injectable ablation platform as a complementary neoadjuvant intervention.

Previous studies demonstrated that ECE could modulate the tumor immune microenvironment, with responses varying across tumor models. In the aggressive 4T1 model, ECE alone reduced granulocytic myeloid-derived suppressor cells (gMDSCs) and lung metastatic burden without significantly increasing CD8^+^ T-cell infiltration or improving survival.^10^ These findings provided a rationale for combining ECE with systemic therapies targeting complementary aspects of tumor immune regulation. Cyclophosphamide has both antineoplastic and dose-dependent immunomodulatory effects, including suppression of regulatory T-cell function under selected dosing conditions.^19^ Previous studies also demonstrated favorable antitumor outcomes with ECE combined with checkpoint blockade or interventions targeting tumor acidosis and regulatory T-cell suppression.^10,20^ In previous ECE combination studies, CD8^+^ T-cell depletion increased lung metastatic burden in 4T1-Luc tumors, providing additional evidence for the potential contribution of T-cell responses to metastatic disease control.^21^ The present study builds on this work by examining residual-tumor immune composition at resection alongside subsequent metastatic outcomes.

ECE–cyclophosphamide combinations were among the groups with the longest observed survival, and the triple regimen reduced tumor volume relative to PD-1 blockade alone (**Figure 2**). In supplementary nonsurgical comparisons, adding either anti-PD-L1 or anti-CTLA-4 to the triple regimen produced no distinguishable improvement in tumor control or survival (**Supplemental Figure S2**). These findings support further evaluation of ECE combined with cyclophosphamide, although the additional benefit of checkpoint blockade remains uncertain.

The resection comparison included saline, ECE–cyclophosphamide, and ECE–cyclophosphamide–anti-PD-1. Our group previously proposed resection to extend metastatic follow-up beyond primary-tumor endpoints in the orthotopic 4T1-Luc model.^22^ In our earlier bicarbonate study, we compared ECE ablation with surgical excision.^21^ In a separate study of murine mammary tumors with spontaneous metastasis, Liu et al. reported stronger tumor-specific T-cell responses and better distant control when selected immunotherapy regimens were given before surgery than when given after surgery.^23^ In the present study, resection provided treated tissue for cellular assessment and enabled continued observation of distant disease. This design allowed us to characterize the immune composition of viable residual tumor at resection alongside subsequent metastatic progression and survival.

At the final presurgical assessment, both ECE–cyclophosphamide groups had smaller primary tumors than saline controls (**Figure 3C**). On day 29, thoracic bioluminescence was lower in both treatment groups than in saline controls (**Figure 4A**). These findings demonstrate that both ECE-containing regimens reduced primary tumor burden before resection and were associated with lower thoracic metastatic signal during the neoadjuvant period.

Both regimens were associated with later metastatic detection and longer survival than saline (**Figure 4C–E**). Metastases were eventually detected in all three groups. Reduced primary burden could limit the continuing contribution of the primary lesion to distant disease, while systemic cyclophosphamide could also influence its course. The reported comparisons did not establish a consistent advantage from adding PD-1 blockade to ECE plus cyclophosphamide. These findings support the potential benefit of ECE-containing regimens for metastatic disease control, although the relative contributions of local ablation and systemic treatment remain unresolved.

Flow cytometry and histologic assessment added complementary information about the tissue remaining after presurgical treatment. Both ECE–cyclophosphamide regimens produced a lower CD45-negative fraction and higher leukocyte (CD45-positive) and T-cell (CD3-positive) fractions, including CD4-positive and CD8-positive T cells, among live recovered cells (**Figure 5**). Higher immune-cell fractions can reflect changes in both the immune and nonimmune compartments as treatment alters the tumor. Histologic assessment retained the tissue context, identifying lymphocytes within non-necrotic tumor regions and yielding higher tissue lymphocyte scores under both regimens (**Figure 6**). Both treatment groups showed lymphocyte enrichment in the remaining tumor alongside lower primary tumor burden relative to saline controls. Together, these complementary measurements demonstrate changes in residual-tumor immune composition, although they do not establish enhanced T-cell function or a causal relationship with metastatic outcomes.

We previously reported increased lymphocyte infiltration after ECE monotherapy in orthotopic 67NR murine mammary tumors and chemically induced rat mammary tumors ^18^. In our earlier bicarbonate study, the effects of T-cell depletion varied by tumor model. CD8 depletion increased lung metastatic burden in mice bearing 4T1-Luc mammary tumors ^21^. In a separate study of subcutaneous CT26 colorectal tumors, Yang et al. reported increased serum inflammatory cytokines within hours of ECE ablation. CD8-positive cells were concentrated around the ablation margins during the first week ^24^. The present study extends this work by assessing T-cell fractions and histologic lymphocyte scores at resection after ECE–cyclophosphamide in 4T1-Luc tumors and following the course of distant disease in the same experiment.

Previous studies of other ablation modalities have demonstrated both favorable antitumor immune responses and increased suppressive myeloid inflammation, depending on the treatment approach and tumor model. ^25,26^ These findings highlight the importance of evaluating the immune composition of viable tissue remaining after ablation rather than considering local tumor destruction alone.

The immune differences observed at resection motivate a closer look at how ethanol exposure shapes the tissue that survives treatment. Our earlier formulation studies showed that ethyl cellulose alters ethanol distribution ^27,28^, and CT imaging in rat liver linked that distribution to the extent of necrosis ^29^. Because ECE controls the localization of ethanol within tissue, its delivery characteristics may influence both the extent of tumor destruction and the composition of tissue remaining after ablation. These established engineering capabilities provide a foundation for investigating how controlled local ablation can be integrated with systemic therapies during the neoadjuvant period. Unlike energy-based ablation technologies, ECE can be delivered by direct injection without specialized energy-delivery equipment, although its procedural and clinical advantages remain to be established.

Future studies should investigate how ethanol distribution and exposure influence surviving tumor-cell populations and subsequent immune responses, building on existing models of polymer-assisted delivery. ^30^ These investigations could help connect the engineering properties of ECE to the biological responses observed following treatment.

Several limitations should be considered. The study was conducted in a single, aggressive metastatic tumor model, and the findings may not generalize to tumors with different immune characteristics. The surgical study did not include cyclophosphamide alone or ECE alone, limiting the ability to distinguish their individual contributions to the observed outcomes. Although increased T-cell representation was observed in viable residual tumor, the study did not directly measure T-cell function, MDSC suppression, or regulatory T-cell activity. Consequently, the relationship between residual-tumor immune composition and subsequent metastatic progression remains associative. Further studies are needed to determine how ECE-mediated tissue injury influences immune-cell function and metastatic disease control.

## Materials and Methods

### Tumor cell lines

The murine luciferase-expressing TNBC cell line 4T1-Luc was provided by Dr. Smita Nair’s lab (Duke University, Durham, NC). Cells were routinely analyzed when frozen cultures were recovered for mycoplasma contamination using MycoAlert (Lonza) by the Immunology Virology Quality Assessment Center (IVQAC). All cells were used within the first 10 passages. 4T1-Luc cells were cultured in Roswell Park Memorial Institute (RPMI) 1640 Medium with 10% fetal bovine serum (FBS), 2 mM L-glutamine, 100 units/ml penicillin, and 100 mg/mL streptomycin. Cells were cultured under standard conditions at 37°C, 5% CO_2_, and 95% humidity.

### Murine mammary tumor models

All animal studies were approved by the Duke University Institutional Animal Care and Use Committee (IACUC, Protocols A160-18-07, A121-21-06, A108-24-05). BALB/c mice were group housed in cages of 5 with standard chow and water ad libitum, unless otherwise specified. Mice were enriched with supplemental housing and bedding. 4T1-Luc tumors were established in 7-8-week-old female BALB/c mice (Charles River Labs) through injection of 5 × 10^5^ cells in 100 μL of serum-free RPMI 1640 in the 4^th^ inguinal mammary fat pad. Mice were euthanized by CO_2_ or isoflurane inhalation and organ removal if tumors exceeded a diameter of 15 mm, a volume of 1500 mm^3^, or another humane endpoint was reached.

### Ethyl-Cellulose Ethanol (ECE) and Sham Ablations

Solutions containing ethanol, ethyl-cellulose (EC), and lidocaine were prepared for ablation 24 hours prior to treatment. 200-proof ethanol (anhydrous ethanol, Koptec, King of Prussia, PA) was mixed with EC (Sigma Aldrich, St. Louis, MO) at 10% w/w concentration and lidocaine at 1% w/w concentration. Mice were anesthetized with inhaled 1-3% isoflurane. A 27G half inch needle was used to inject 6 mL/kg (100-150 μL) of ECE into the center of the tumor ^28^. Mice were monitored for adverse events for 1 hour after ablations. Sham ablations were performed by injecting the same volume of saline in lieu of ECE.

### Systemic Treatments

Sys CP (Sigma Aldrich, St. Louis, MO) was administered via intraperitoneal injection at 200 mg/kg. ICB therapy consisted of αPD-1 (BioXcell, clone RPM1-14) administered via intraperitoneal injection at 20 mg/kg.

### Tumor Resection Surgery

Tumor resection was performed by Dr. Clay Rouse D.V.M. (Duke University, Durham, NC). Mice were anesthetized with 1-3% inhaled isoflurane via a nose cone and 1-5 mg/kg meloxicam via subcutaneous injection pre-operation. Mice were shaved with an electric razor around the tumor site. 10% povidone iodine was applied to the tumor region and removed with 70% ethanol. The tumor was carefully removed using sterile surgical tools. 1-2 drops of bupivacaine were applied along the surgical excision site as a topical anesthetic. A simple-interrupted suture technique with 5-0 Vicryl was used to close the wound, and 9 mm autoclips were used as a secondary closure method. Mice were placed on a heating pad and were monitored until recovered from anesthesia. 24 hours post-operation, a second dose of 1-5 mg/kg meloxicam was administered subcutaneously with continued daily monitoring. Following resection, a tumor wedge was collected for flow cytometry, and the remaining tissue was fixed in formalin for histopathological analysis.

### Tumor Growth and Survival

Tumor volume was measured using calipers every 3-5 days following treatment. Mice were euthanized if tumors exceeded a volume of 1500 mm^3^. If the mouse died or a humane endpoint was met before the maximum tumor burden, the humane endpoint was recorded as an adverse effect. If the mice survived to day 60, they were euthanized to collect lungs for metastatic analysis.

### IVIS Imaging

Mice were injected intraperitoneally with 100 mg/kg D-luciferin (Thermo Scientific) dissolved in 100 μL of sterile saline. After 15 minutes, the mice were imaged using a whole-body, in vivo IVIS Kinetic imaging system (Revvity, Waltham, MA) in the supine position while under isoflurane anesthesia. Images were acquired with an exposure time of 5 seconds. To minimize stress, mice were only imaged at the indicated timepoints (**Figure 1B**). Living Image was used to select regions of interest for the primary tumor site and metastatic lung site and calculate the total flux (photons/second). Metastatic disease was considered detectable when thoracic bioluminescence exceeded the predefined threshold of 0.1 × 10^9^ photons/second or when metastases were identified in excised lungs at the survival endpoint.

### Flow Cytometry

A wedge resection was cut from the full harvested tumor, approximately 6 mm in length. The remaining tumor was sent for histopathology analysis, described below. Tumor wedges were minced into small pieces and then digested in RPMI 1640 containing 100 U/mL DNase I (Millipore Sigma, Burlington, MA) and 100 μg/mL Liberase (Roche, Basel, Switzerland). Digesting tumors were placed in a shaker incubator for 45 min at 37°C. The solution was then pressed through a 70 μm strainer and rinsed with phosphate-buffered saline (PBS). The solution was centrifuged at 300×g for 10 min, decanted, and washed with PBS. Digested cells were stained with Zombie Aqua viability dye (Biolegend, San Diego, CA) for 15 min at room temperature, washed with FACS buffer (PBS + 2% FBS), and stained with the following panel: anti-CD45-APC-Cy7 (clone 30-F11, Biolegend), anti-CD3-PE-Cy7 (clone 145-2C11, Thermo Fisher), anti-CD11b-BV650 (clone M1/70, Thermo Fisher), anti-CD4-BV786 (clone GK1.5, Biosciences), and anti-CD8-FITC (clone 53-6.7, Thermo Fisher). Data was acquired on BD LSRFortessa Cell Analyzer and analyzed using FlowJo software.

### Histopathology Analysis

Tumors and perfused lungs were fixed in formalin and, if needed, transferred to 70% ethanol after 24 hours. Samples were submitted to the Duke Biorepository & Precision Pathology Center (BRPC) to be paraffin embedded and stained with either hematoxylin and eosin (H&E) or CD4^+^CD8^+^ duplex immunohistochemistry (IHC). The duplex IHC antibody staining sequence was CD4 (4SM95) at 1:50 dilution, then CD8a (4SM15) at 1:200 dilution. Slides were scanned by Duke BRPC. Samples were assessed for presence of tumor-infiltrating lymphocytes (TIL) by a board-certified veterinary pathologist. TILs were scored from 0 (no TIL in section) to 4 (abundant) as shown in **Supplementary Table 1**. TIL evaluation was performed on H&E section in conjunction with CD4^+^CD8^+^ duplex IHC and scores assigned based on average assessment of the entire section, excluding necrotic tumor regions and non-tumor regions. Due to some non-specific and variable staining of CD4^+^CD8^+^ duplex IHC, particularly with respect to CD4 cells, individual TIL counts were not performed.

### Statistical Analysis

Statistical analyses were performed using JMP software. One way ANOVA was performed for parametric analyses, and post-hoc multiple comparisons were performed using Tukey’s HSD (honestly significant difference) test. Kruskal-Wallis’s test was used to determine statistical differences for non-parametric analyses, followed by post-hoc multiple comparisons by Wilcoxon test. The analyses were performed on a 95% confidence interval and p<0.05 was used as the significance cutoff. Statistical analysis for survival curves was performed using GraphPad Prism. Survival curves were quantified using Kaplan-Meier analysis, and a log-rank (Mantel-Cox) test was used to determine statistical differences (p<0.05).

### Artificial Intelligence Disclosure

The authors acknowledge the use of ChatGPT (accessed November 2026) to edit and reorganize the Introduction and Discussion sections for clarity and flow. All AI-assisted text was reviewed and revised by the authors to ensure accuracy and clarity of meaning.

## Conclusions

ECE ablation combined with systemic cyclophosphamide, with or without PD-1 blockade, reduced primary tumor burden, delayed metastatic detection, and prolonged survival relative to saline controls in our resection study of orthotopic 4T1-Luc mammary tumors. These disease outcomes were accompanied by higher T-cell fractions among live cells recovered from treated tumors and more prominent lymphocytic infiltrates in tissue sections. Together with the nonsurgical comparison, these findings support further development of ECE-containing combinations through assessment of local tumor control, treated-tumor immune composition, and subsequent disease progression.

## References

1. Liu J, Blake SJ, Yong MCR, et al. Improved E>icacy of Neoadjuvant Compared to Adjuvant Immunotherapy to Eradicate Metastatic Disease. Cancer Discov. 2016;6(12):1382–1399. doi:10.1158/2159-8290.cd-16-0577

2. Page DB, Yuan J, Redmond D, et al. Deep Sequencing of T-cell Receptor DNA as a Biomarker of Clonally Expanded TILs in Breast Cancer after Immunotherapy. Cancer Immunol Res. 2016;4(10):835–844. doi:10.1158/2326-6066.cir-16-0013

3. van den Bijgaart RJE, Schuurmans F, Fütterer JJ, Verheij M, Cornelissen LAM, Adema GJ. Immune Modulation Plus Tumor Ablation: Adjuvants and Antibodies to Prime and Boost Anti-Tumor Immunity In Situ. Front Immunol. 2021;12:617365. doi:10.3389/fimmu.2021.617365

4. Shi L, Wang J, Ding N, et al. Inflammation induced by incomplete radiofrequency ablation accelerates tumor progression and hinders PD-1 immunotherapy. Nat Commun. 2019;10(1):5421. doi:10.1038/s41467-019-13204-3

5. Morhard R, Nief C, Barrero Castedo C, et al. Development of enhanced ethanol ablation as an alternative to surgery in treatment of superficial solid tumors. Sci Rep. 2017;7(1):8750. doi:10.1038/s41598-017-09371-2

6. Nief C, Morhard R, Chelales E, et al. Polymer-assisted intratumoral delivery of ethanol: Preclinical investigation of safety and e>icacy in a murine breast cancer model. PLOS ONE. 2021;16(1):e0234535. doi:10.1371/journal.pone.0234535

7. Chelales E, Morhard R, Nief C, et al. Radiologic-pathologic analysis of increased ethanol localization and ablative extent achieved by ethyl cellulose. Sci Rep. 2021;11(1):20700. doi:10.1038/s41598-021-99985-4

8. Lai YE, Morhard R, Ramanujam N, Nolan MW. Minimally invasive ethyl cellulose ethanol ablation in domesticated cats with naturally occurring head and neck cancers: Six cats. Vet Comp Oncol. 2021;19(3):492–500. doi:10.1111/vco.12687

9. Quang TT, Yang J, Kaluzienski ML, et al. In Vivo Evaluation of Safety and E>icacy of Ethyl Cellulose-Ethanol Tissue Ablation in a Swine Cervix Model. Bioengineering. 2023;10(11):1246. doi:10.3390/bioengineering10111246

10. Nief CA, Swartz AM, Chelales E, et al. Ethanol Ablation Therapy Drives Immune-Mediated Antitumor E>ects in Murine Breast Cancer Models. Cancers. 2022;14(19):4669. doi:10.3390/cancers14194669

11. Schmid P, Cortes J, Dent R, et al. Overall Survival with Pembrolizumab in Early-Stage Triple-Negative Breast Cancer. N Engl J Med. 2024;391(21):1981–1991. doi:10.1056/nejmoa2409932

12. Pusztai L, Denkert C, O’Shaughnessy J, et al. Event-free survival by residual cancer burden with pembrolizumab in early-stage TNBC: exploratory analysis from KEYNOTE-522. Ann Oncol. 2024;35(5):429–436. doi:10.1016/j.annonc.2024.02.002

13. Lutsiak MEC, Semnani RT, De Pascalis R, Kashmiri SVS, Schlom J, Sabzevari H. Inhibition of CD4+25+ T regulatory cell function implicated in enhanced immune response by low-dose cyclophosphamide. Blood. 2005;105(7):2862–2868. doi:10.1182/blood-2004-06-2410

14. Kim IS, Gao Y, Welte T, et al. Immuno-subtyping of breast cancer reveals distinct myeloid cell profiles and immunotherapy resistance mechanisms. Nat Cell Biol. 2019;21(9):1113–1126. doi:10.1038/s41556-019-0373-7

15. Aslakson CJ, Miller FR. Selective events in the metastatic process defined by analysis of the sequential dissemination of subpopulations of a mouse mammary tumor. Cancer Res. 1992;52(6):1399–1405.

16. Pulaski BA, Ostrand-Rosenberg S. Mouse 4T1 breast tumor model. Curr Protoc Immunol. 2001;Chapter 20:Unit 20.2. doi:10.1002/0471142735.im2002s39

17. Schrors B, Boegel S, Albrecht C, et al. Multi-Omics Characterization of the 4T1 Murine Mammary Gland Tumor Model. Front Oncol. 2020;10:1195. doi:10.3389/fonc.2020.01195

18. Nief CA, Swartz AM, Chelales E, et al. Ethanol Ablation Therapy Drives Immune-Mediated Antitumor E>ects in Murine Breast Cancer Models. Cancers. 2022;14(19):4669. doi:10.3390/cancers14194669

19. Lutsiak MEC, Semnani RT, De Pascalis R, Kashmiri SVS, Schlom J, Sabzevari H. Inhibition of CD4(+)25+ T regulatory cell function implicated in enhanced immune response by low-dose cyclophosphamide. Blood. 2005;105(7):2862–2868. doi:10.1182/blood-2004-06-2410

20. Nief CA, Gonzales A, Chelales E, et al. Targeting Tumor Acidosis and Regulatory T Cells Unmasks Anti-Metastatic Potential of Local Tumor Ablation in Triple-Negative Breast Cancer. Int J Mol Sci. 2022;23(15):8479. doi:10.3390/ijms23158479

21. Nief CA, Gonzales A, Chelales E, et al. Targeting Tumor Acidosis and Regulatory T Cells Unmasks Anti-Metastatic Potential of Local Tumor Ablation in Triple-Negative Breast Cancer. Int J Mol Sci. 2022;23(15):8479. doi:10.3390/ijms23158479

22. Chelales E. Injectable Ablation Technique for Cancer Treatment Across Clinical Settings. Doctoral dissertation. Duke University; 2023.

23. Liu J, Blake SJ, Yong MCR, et al. Improved E>icacy of Neoadjuvant Compared to Adjuvant Immunotherapy to Eradicate Metastatic Disease. Cancer Discov. 2016;6(12):1382–1399. doi:10.1158/2159-8290.CD-16-0577

24. Yang J, Morhard R, Huth H, et al. Antitumoral immunity induced by gel ethanol ablation to treat unresectable colorectal cancer metastases in the liver. PLOS ONE. 2026;21(4):e0347625. doi:10.1371/journal.pone.0347625

25. Qu S, Worlikar T, Felsted AE, et al. Non-thermal histotripsy tumor ablation promotes abscopal immune responses that enhance cancer immunotherapy. J Immunother Cancer. 2020;8(1):e000200. doi:10.1136/jitc-2019-000200

26. Shi L, Wang J, Ding N, et al. Inflammation induced by incomplete radiofrequency ablation accelerates tumor progression and hinders PD-1 immunotherapy. Nat Commun. 2019;10(1):5421. doi:10.1038/s41467-019-13204-3

27. Morhard R, Nief C, Barrero Castedo C, et al. Development of enhanced ethanol ablation as an alternative to surgery in treatment of superficial solid tumors. Sci Rep. 2017;7(1):8750. doi:10.1038/s41598-017-09371-2

28. Nief C, Morhard R, Chelales E, et al. Polymer-assisted intratumoral delivery of ethanol: Preclinical investigation of safety and e>icacy in a murine breast cancer model. PloS One. 2021;16(1):e0234535. doi:10.1371/journal.pone.0234535

29. Chelales E, Morhard R, Nief C, et al. Radiologic-pathologic analysis of increased ethanol localization and ablative extent achieved by ethyl cellulose. Sci Rep. 2021;11(1):20700. doi:10.1038/s41598-021-99985-4

30. Adrianzen Alvarez DR, Landeta Orozco ES, Ramanujam N, Mueller JL, Katz DF. Mechanistic model of phase-transitioning therapeutics injected into poroelastic tissue for improved targeting of superficial tumors. Sci Rep. 2026;16(1):10403. doi:10.1038/s41598-026-40299-8

