## Supplemental Information for "Ethyl cellulose ethanol as a biomaterial platform for neoadjuvant immunomodulation"

**Supplementary Table 1.** Scoring criteria for tumor infiltrating lymphocytes performed on H&E section in conjunction with CD4^+^CD8^+^ duplex IHC.

| Score | Label | Criteria |
| --- | --- | --- |
| 0 | None | No TIL in section |
| 1 | Minimal | Only scattered TIL, individualized with large areas of the tumor without lymphocyte infiltration |
| 2 | Mild | Mild TIL, individualized, each field may contain low numbers |
| 3 | Moderate | Abundant TIL, moderate numbers TIL present in every field, do not aggregate |
| 4 | Severe | Abundant TIL in every field with aggregates present |

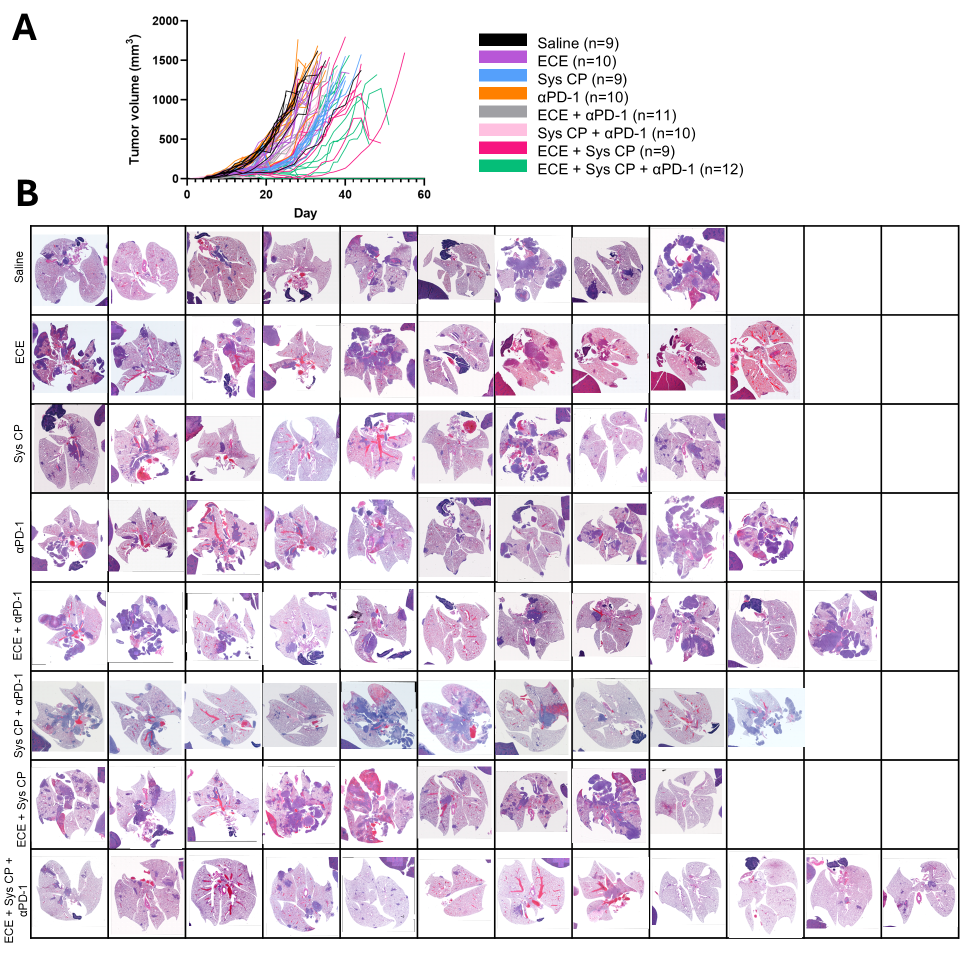

**Supplemental Figure S1. Triple therapy ECE + Sys CP + αPD-1 reduces metastatic burden.** (A) Individual mouse tumor growth curves until survival endpoint, determined by caliper measurements of primary tumor of control and treatment groups. Number of mice per group is indicated in the figure legend. (B) Lung H&E at survival endpoint of all control and treated mice.

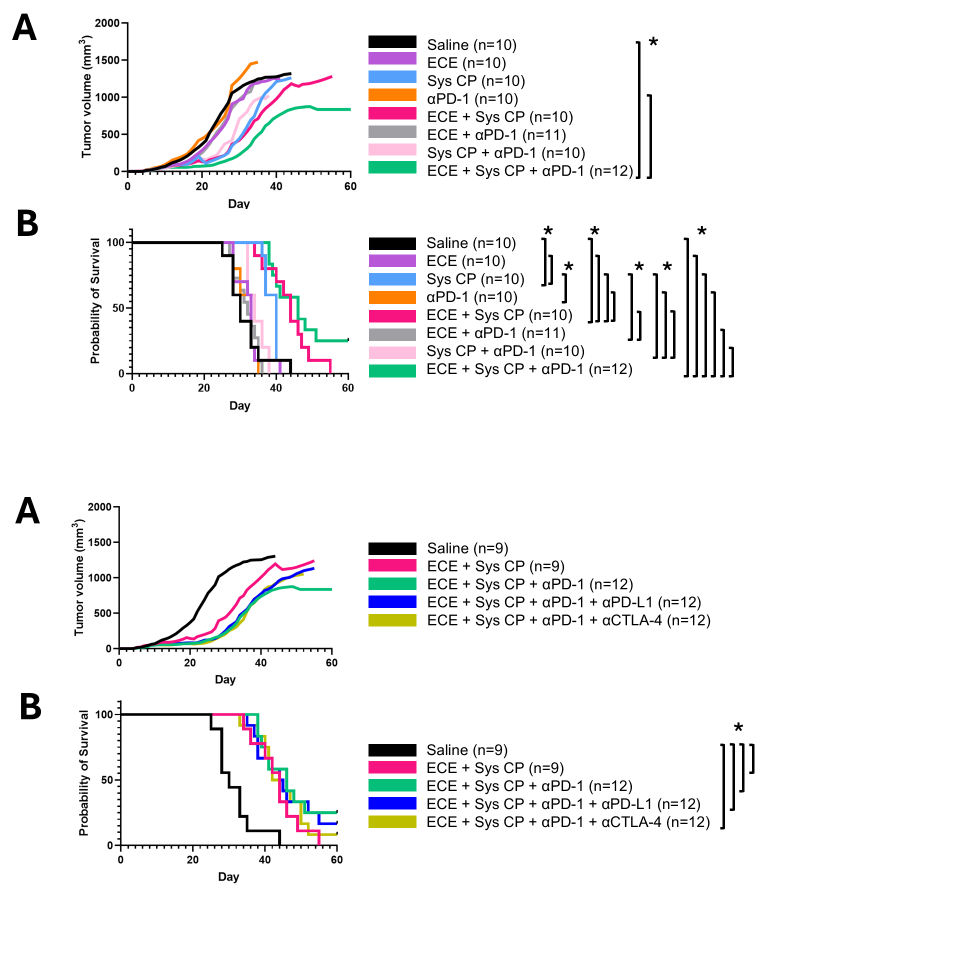

**Supplemental Figure S2. Addition of αPD-L1 or αCTLA-4 has no distinguishable benefit over combination therapies ECE + Sys CP and ECE + Sys CP + αPD-1.** (A) Average tumor growth curves determined by caliper measurements for control, double therapy, triple therapy, and quadruple therapies. Statistical differences of Day 60 post-inoculation determined by ANOVA and post-hoc Tukey’s HSD; significance (p<0.05). (B) Survival curves for each treatment group. Statistical differences determined by log-rank (Mantel-Cox) test; significance (p<0.05). Number of mice per group is indicated in the figure legend.

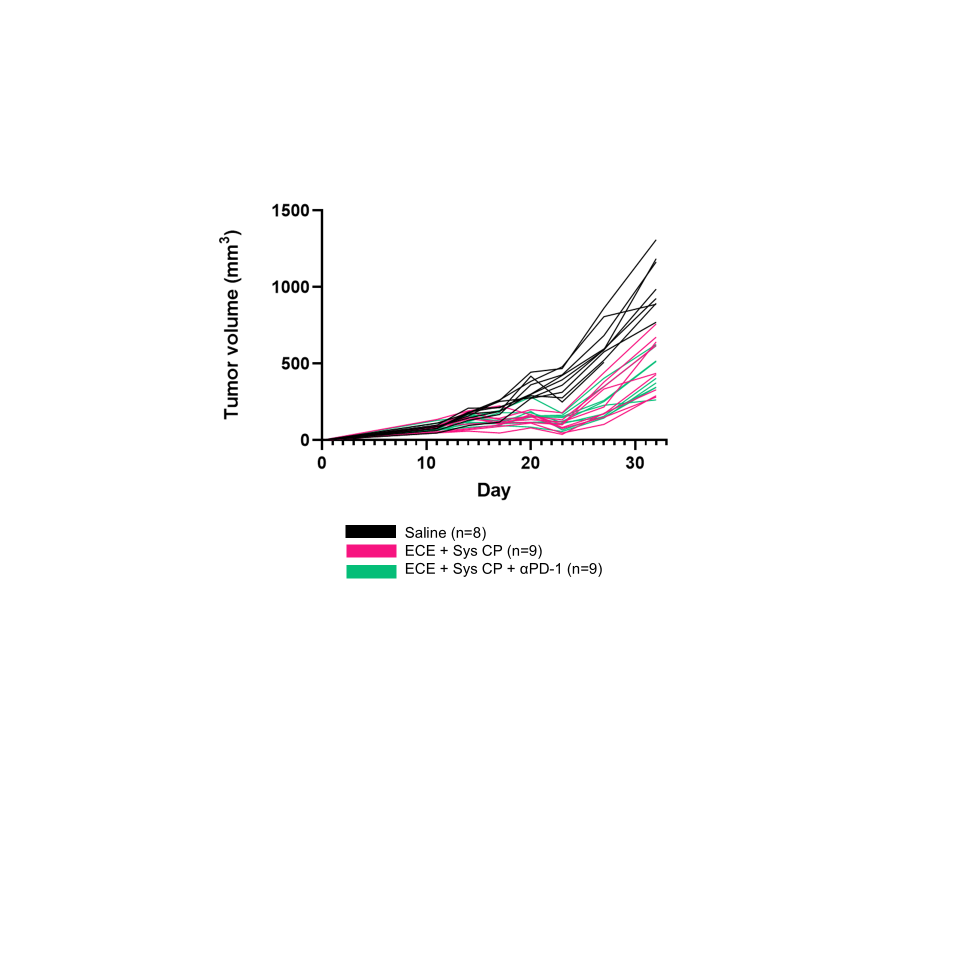

**Supplemental Figure S3. Neoadjuvant therapies ECE + Sys CP and ECE + Sys CP + αPD-1 reduce tumor growth before surgery.** Individual mouse tumor growth curves until day of surgery, determined by caliper measurements of primary tumor of control and neoadjuvant therapy groups. Number of mice per group is indicated in the figure legend.

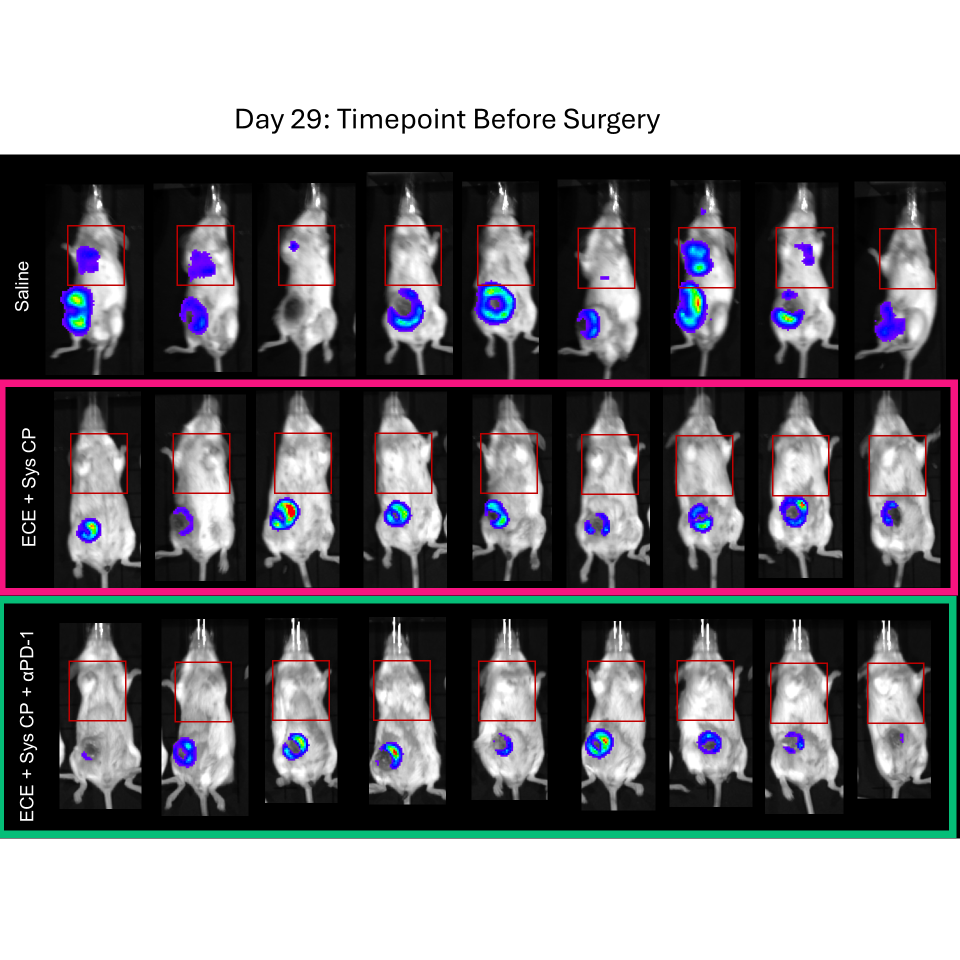

**Supplemental Figure S4. Neoadjuvant therapies ECE + Sys CP and ECE + Sys CP + αPD-1 delay metastases before surgery.** IVIS signal of mouse’s thoracic cavity at timepoint before surgery (Day 29). Red box indicates the region of interest.

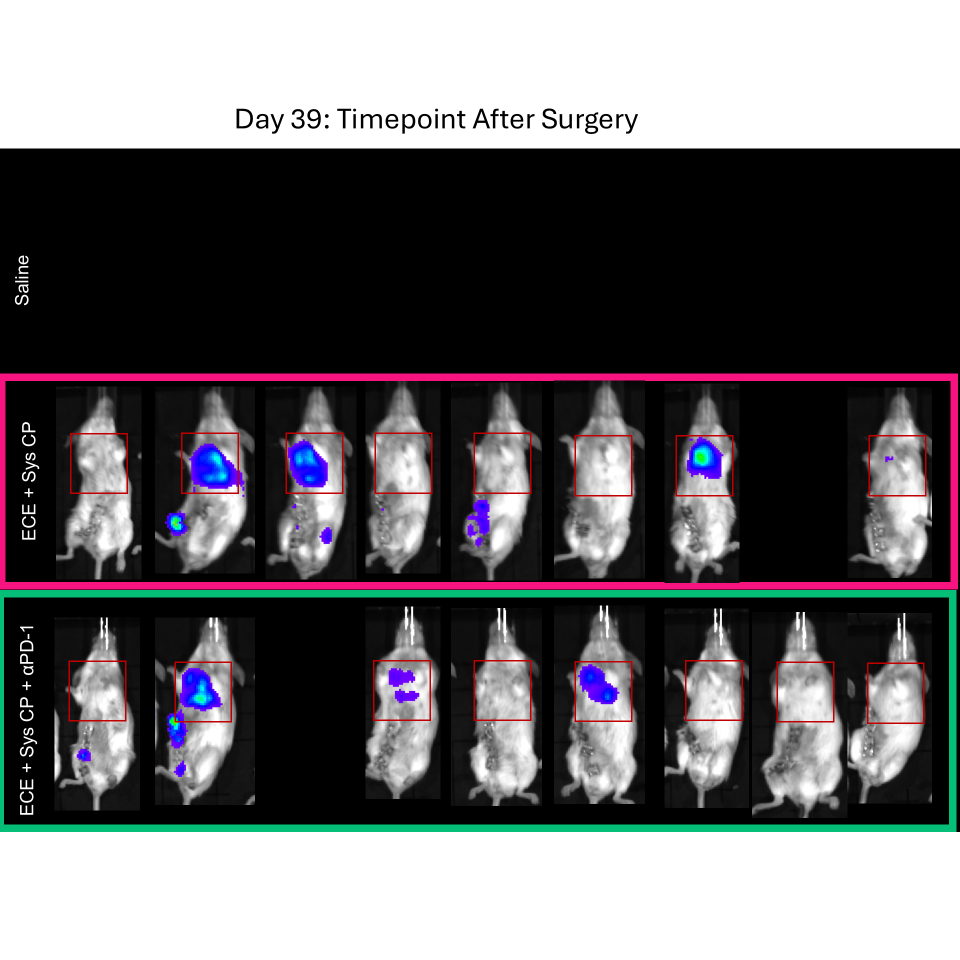

**Supplemental Figure S5. Neoadjuvant therapies ECE + Sys CP and ECE + Sys CP + αPD-1 delay metastases before surgery.** IVIS signal of mouse’s thoracic cavity at timepoint after surgery (Day 39). Red box indicates the region of interest. All saline control mice died or were euthanized due to humane endpoint before Day 39; therefore, there are no comparative images of metastatic growth.
